# Sequence-Encoded Solvation Governs the Thermal Compaction of Disordered Proteins

**DOI:** 10.64898/2026.12.27.777055

**Authors:** Taseef Rahman

## Abstract

**Motivation:** Most intrinsically disordered proteins (IDPs) compact as temperature increases, a response that tunes the conformations they present to binding partners, yet no sequence model predicts it. Models trained on simulated ensembles give IDP dimensions at a single temperature, and the one model that takes temperature as an input can only predict expansion.

**Results:** We present ResponseNet, the first sequence model that predicts how IDPs respond to temperature and explains each prediction in physical terms. Trained on about 10,000 simulated disordered regions in each of three coarse-grained force fields, it outputs a temperature curve of chain size whose slope is the fixed-solvent susceptibility, together with two solvation terms. Against all 18 measured temperature series of 16 held-out constructs, it predicts compaction in nearly every series that compacts in vitro, whereas the same network without the solvation terms predicts expansion throughout. ResponseNet reaches *R*^2^ of 0.89 and 0.86 on homology-clustered folds and 0.85 and 0.84 on Viruses, a kingdom held out of training, level with or ahead of gradient-boosted trees and ahead of protein language models. Its physical structure pays off where simulations are scarce, extending predictions beyond the trained temperatures and lifting a sparsely simulated force field from *R*^2^ of 0.53 to 0.75. The decomposition reveals a simple principle, in which charged residues drive compaction through solvation while aromatic residues oppose it, and flags the low-charge, elastin-like chains that compact through other routes.

**Availability and Implementation:** Code and trained models are available at https://github.com/Sabian98/responsenet.

## 1. Introduction

Intrinsically disordered proteins (IDPs) and disordered regions make up about a third of eukaryotic proteomes, and because they lack a fixed structure their size and shape shift with solution conditions. Temperature is among the strongest of these conditions. Single-molecule FRET, small-angle X-ray scattering (SAXS), dynamic light scattering (DLS) and diffusion NMR show that most IDPs become more compact as temperature increases (Wuttke et al., 2014; Ciasca et al., 2012; English et al., 2019; Jephthah et al., 2019), a response opposite to that of a simple polymer in good solvent and one that is set largely by how water solvates the chain (Wuttke et al., 2014). This response tunes the conformations that disordered regions present to binding partners, and it underlies the design of thermoresponsive protein polymers.

Predicting the temperature response from sequence has nevertheless remained out of reach. Coarse-grained (CG) force fields simulate single disordered chains quickly (Tesei and Lindorff-Larsen, 2023; Joseph et al., 2021; Tejedor et al., 2025), but temperature enters them only through explicitly temperature-dependent terms, and each temperature series requires its own set of simulations. Sequence models trained on simulated ensembles, such as ALBATROSS (Lotthammer et al., 2024), the predictors of the IDRome (Tesei et al., 2024), GeoGraph (Quinn et al., 2025) and the generative model STARLING (Novak et al., 2026), predict dimensions at a single temperature. The one model that takes temperature as an input (Chao et al., 2023) learns from a force field whose interactions do not depend on temperature, so its chains can only expand as temperature increases. Temperature-dependent CG models (Dignon et al., 2019; Chakravarti and Joseph, 2025) and temperature-conditioned generators of folded proteins (Janson et al., 2025) complete the picture, but none of them is a learned sequence model of the temperature response of IDPs.

Here we build such a model and make its output explain itself. We start from a “calibrated” description of the temperature response of simulated IDP ensembles, in which the response of each chain splits into a fixed-solvent susceptibility, obtained from the fluctuation–response relation, and two solvation terms with analytic strengths, one built on the temperature-dependent hydration free energies of Chen and Zeng (2026). ResponseNet learns these physically defined quantities from sequence. Its size output is a smooth curve in temperature, so its susceptibility is the curve’s derivative, and its solvation outputs keep their physical meaning. We evaluate it against leakage through homology clusters and a held-out kingdom, compare it with measured temperature series of held-out proteins, and use the decomposition to explain which residues set the response and which chains compact through other routes.

## 2. Data and model

### 2.1 Simulated temperature response and its decomposition

Training labels come from simulated ensembles of 10,282 disordered regions from across the tree of life (Velasquez and Rahman, 2026), each simulated in two CG force fields, CALVADOS-2 (Tesei and Lindorff-Larsen, 2023) and Mpipi-Recharged (Tejedor et al., 2025), with a subset of 1,107 regions in Mpipi-GG (Joseph et al., 2021). For each chain we use the mean radius of gyration ⟨*R*_*g*_⟩ and the fixed-solvent susceptibility of *R*_*g*_,

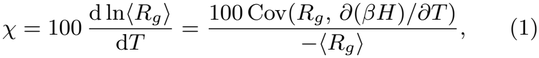

which the fluctuation–response relation gives from one simulation in units of percent per kelvin. CALVADOS-2 and Mpipi-GG labels exist at five temperatures (278, 288, 300, 310 and 320 K), and Mpipi-Recharged labels at 300 K. The “plain” force fields lack the temperature-dependent solvation that compacts IDPs, which the “calibrated” model adds as two forcings on charged groups and on transfer free energies (TEA) (Chen and Zeng, 2026), with strengths *γ*_*h*_ and *γ*_TEA_ set against smFRET temperature series of four calibration constructs (Wuttke et al., 2014). Their contributions follow from the covariances *C*_hyd_ and *C*_TEA_ of *R*_*g*_ with each forcing energy at 300 K, so that the temperature response is

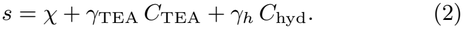

Mpipi-Recharged and Mpipi-GG take their temperature dependence only from these solvation terms, whereas CALVADOS-2 also carries temperature-dependent electrostatics in *χ*.

### 2.2 ResponseNet

ResponseNet reads each residue as a one-hot vector with its charge, hydropathy and CALVADOS-2 stickiness, and passes the sequence through five residual blocks of one-dimensional convolutions with dilations from 1 to 16, so that later blocks see residues up to about 120 positions apart (Fig. 1a). Mean and attention pooling turn chains of any length into one vector, which is joined with log chain length and a learned embedding of the force field and passed to two heads. The first head predicts ln ⟨*R*_*g*_⟩ as a quadratic in *τ* = (*T* − 300 K)*/*20 K, and the susceptibility is its analytic derivative,

**Figure 1.**
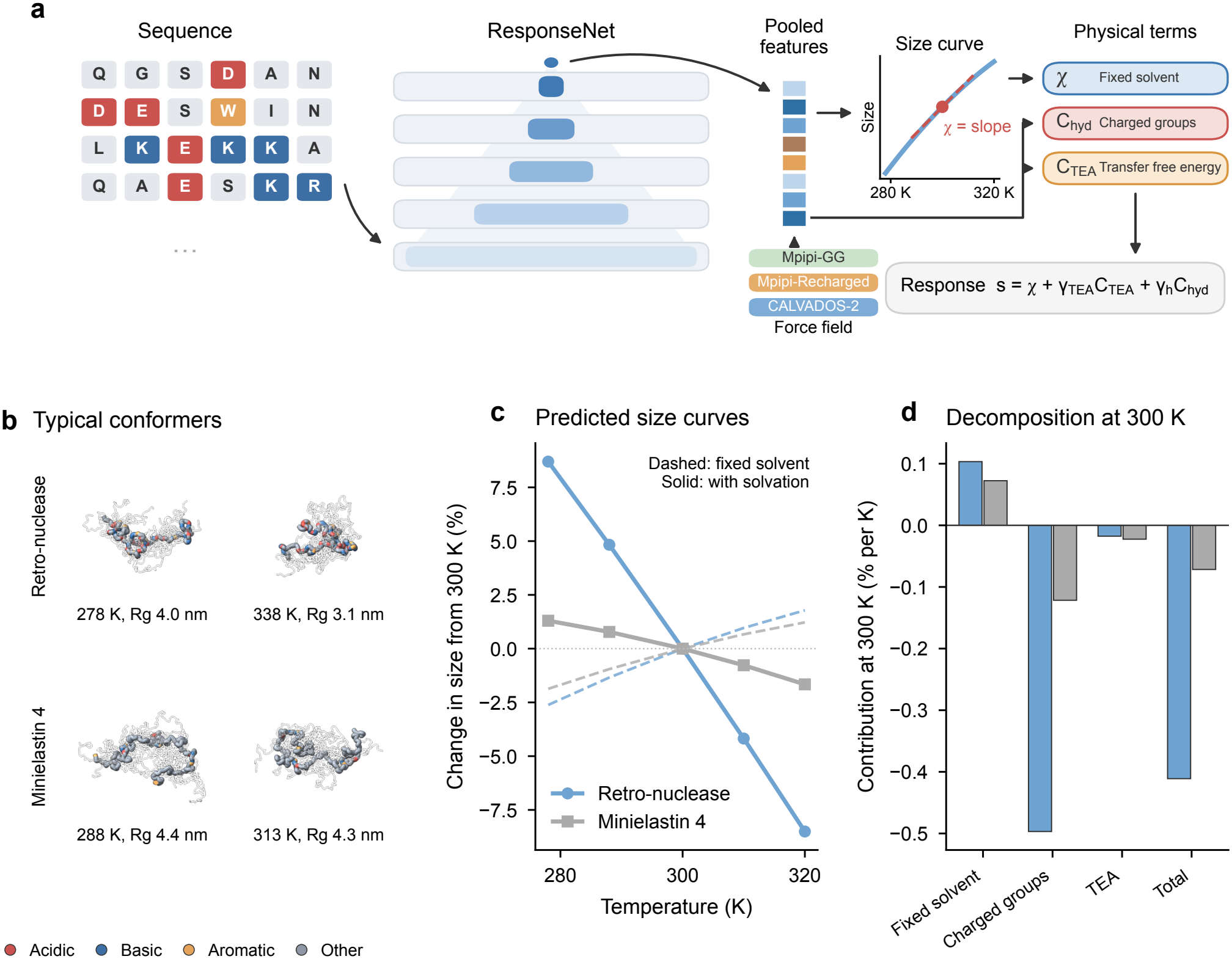
ResponseNet predicts the temperature response of disordered proteins as physically defined terms. (a) ResponseNet reads the sequence through stacked convolution blocks (shading marks the stretch of sequence that one output reads), and the pooled features, joined with an embedding of the force field, predict a size curve whose slope is the fixed-solvent term *χ* and two solvation terms at 300 K, which sum to the response *s*. (b) Typical CALVADOS-2 conformers of retro-nuclease, rich in charged residues, and minielastin 4, which carries few, at a low and a high temperature (338 K is the top of the measured range of retro-nuclease), chosen at the mean *R*_*g*_ of the “calibrated” ensemble and drawn at one scale, with eight conformers of each ensemble superposed behind them for display. (c) Predicted size curves of the two chains without (dashed) and with (solid) the solvation terms. (d) The predicted terms at 300 K, in the colors of panel c. The solvation terms turn the expansion of retro-nuclease into compaction and leave minielastin 4 nearly flat.

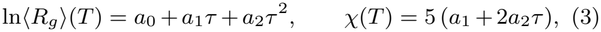

so that sizes and slopes are one function, in the spirit of Sobolev training (Czarnecki et al., 2017) and of learning energies and forces together in machine-learned potentials (Chmiela et al., 2017). The second head predicts *C*_hyd_ and *C*_TEA_, and Eq. (2) assembles the response with the strengths kept outside the network, so that the model transfers to any *γ* without retraining. The loss sums the mean squared errors of ln ⟨*R*_*g*_⟩, *χ* and the two covariances, each divided by its spread across chains, with *χ* errors weighted by the inverse variance of each label (clipped to 0.25 to 4 times the median weight) and terms without labels skipped. Before building the model we checked the functional form on the labels themselves. Within its noise, *χ* varies linearly with temperature across the five temperatures, as Eq. (3) assumes, and quadratic fits to each chain’s five sizes recover the fluctuation *χ* without bias (regression slope 0.88 to 0.90).

## 3. Evaluation built against leakage

Disordered regions come in families, so random folds would place close relatives on both sides of a split. We therefore clustered all chains with MMseqs2 (Steinegger and Söding, 2017) at 30% identity and 80% coverage, with low-complexity masking turned off since disordered regions are mostly of low complexity, which gave 7,998 clusters, and ran five-fold cross-validation over clusters. As a harder test we held out a whole kingdom, training on all chains outside Viruses and testing on the 1,025 regions from Viruses, after also removing the few chains from other kingdoms that share a cluster with one of them. As references we fit gradient-boosted trees to 33 sequence descriptors (composition, net charge, charge and hydropathy patterning, stickiness and length), linear rules on charge and length, and the same heads on frozen embeddings of three protein language models, ESM-2 at 8M and 650M parameters (Lin et al., 2023) and IDP-ESM2-150M, an ESM-2 model further pretrained on disordered regions (Quinn et al., 2025). We also reimplemented the method of Chao et al. (2023), a feed-forward network on distance-weighted counts of residue pairs with temperature as an input, from its description, since its code carries no license and no trained weights, and trained it both as published, on “plain” CALVADOS-2 sizes, and with the calibrated response as its target. Every ResponseNet setting was trained with five seeds (AdamW, one-cycle schedule over 40 epochs, batches of 32 chains, the best checkpoint on 10% of the training clusters kept), and we report the mean and its standard error. The network has 0.52 million parameters, and one model trains in about 11 minutes when Viruses are held out and 40 minutes for the five-fold cross-validation on a single Mac GPU.

For comparison with experiment we took the measured series from a census of the literature, which found 107 temperature series of disordered and unfolded chains in 26 papers. Setting aside the 20 series already used to calibrate or test the BENDER ensembles, we listed every series of a single disordered or unfolded chain whose size was reported quantitatively, without denaturant, at ambient pressure and at three or more temperatures, with data we could obtain, which gave 24 series. The list includes elastin-like chains that carry almost no charge, for which the charge-based solvation terms should contribute little. Eighteen of the 24 series enter the comparison, since four p53 variants were measured at a single temperature, one prothymosin *α* series shares its protein and labels with a calibration construct, and one elastin-like series reflects self-association rather than a single chain. We read their values from tables or digitized them from figures, and computed each slope 100 d ln *A/*d*T* by weighted least squares over the measured temperatures, with *A* the radius of gyration, the hydrodynamic radius or, for smFRET, the radius of gyration of the labeled segment. We simulated each construct at its measured conditions in both force fields and obtained the “calibrated” slopes by reweighting the “plain” ensembles with the solvation forcings, using the matching observable, the Kirkwood estimate for hydrodynamic radii (Kirkwood and Riseman, 1948).

## 4. Results

### 4.1 Solvation terms decide whether chains compact as temperature increases

We first asked whether predictions agree with experiment on proteins none of the models had seen. For every qualifying measured series (18 series of 16 constructs, Section 3 and Table 1), taken from DLS, SAXS, diffusion NMR, sedimentation and smFRET (English et al., 2018, 2019; Greenland et al., 2018; Lyons et al., 2013; Aznauryan et al., 2013; Stenzoski et al., 2018; Jephthah et al., 2019; Ciasca et al., 2012; Inoue et al., 2025; Munshi et al., 2018), we computed the slope of the measured size over the measured temperatures and compared it with the “calibrated” simulations of each construct and with ResponseNet’s prediction from sequence alone (Fig. 2). Strikingly, the two disagree with the “plain” description in the same way. Wherever experiment shows compaction, the “calibrated” simulations and ResponseNet predict compaction too (31 of 32 comparisons across the two force fields), whereas the “plain” simulations and the same network trained without the solvation terms predict expansion in every case. So does the method of Chao et al. (2023) trained as published, which predicts compaction in none of the 16 compacting CALVADOS-2 series. The solvation terms, not the network, therefore decide the direction of the response, which agrees with the solvation picture drawn from smFRET temperature series (Wuttke et al., 2014).

**Figure 2.**
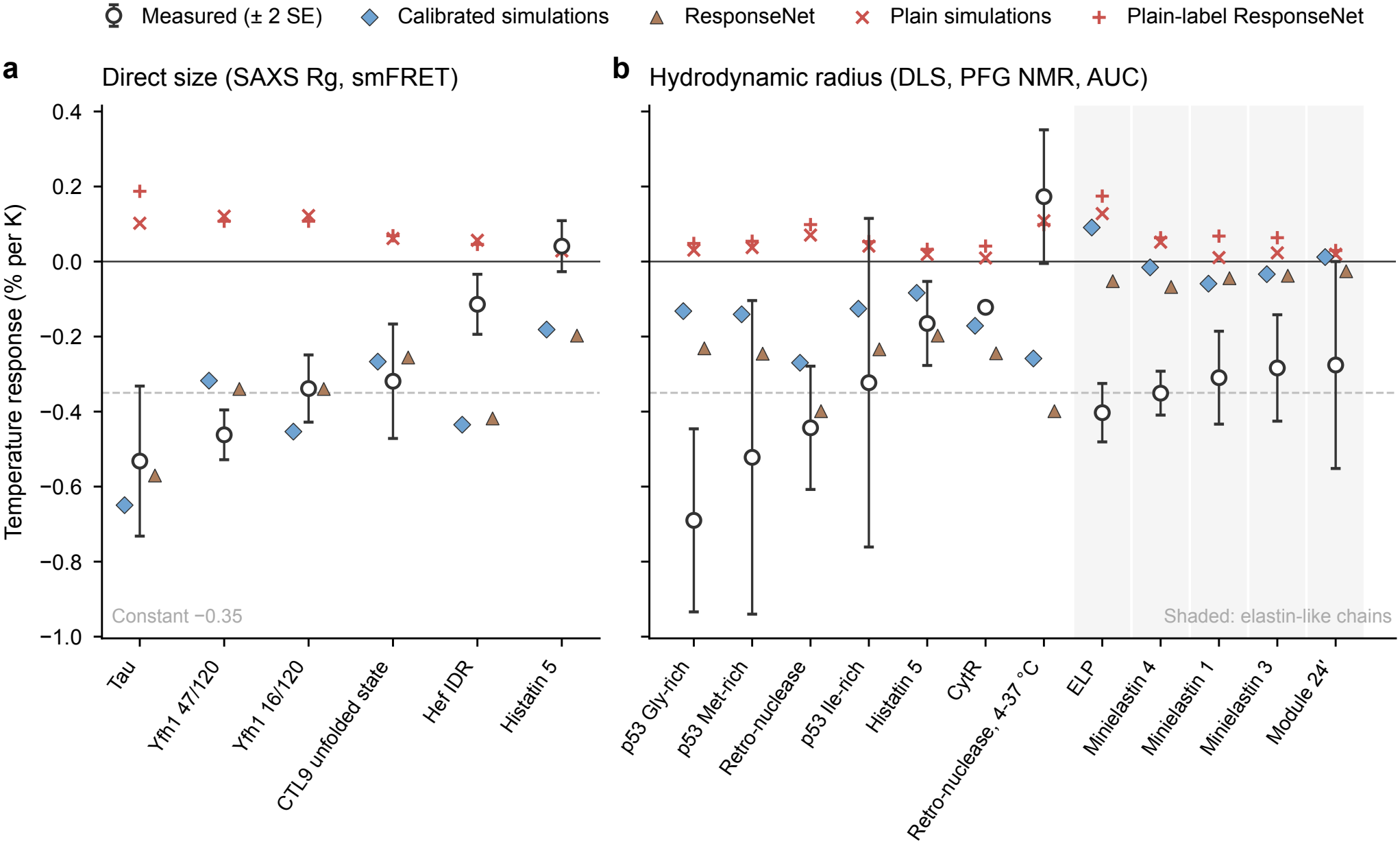
Solvation terms decide whether held-out proteins compact as temperature increases. Measured temperature response (circles, *±* two standard errors) of held-out constructs against the “calibrated” simulations, ResponseNet, the “plain” simulations and ResponseNet trained without the solvation terms, all for CALVADOS-2. (a) Series measured as direct sizes by SAXS and smFRET. (b) Series measured as hydrodynamic radii by DLS, diffusion NMR and sedimentation, with elastin-like chains shaded. The dashed line marks the mean BENDER response (−0.35% per K). ResponseNet gives the response at 300 K and 150 mM salt, and the simulations give it at each experiment’s conditions.

**Table 1.** Accuracy of each model. *R*^2^ of the simulated total response across homology folds and on regions from Viruses held out of training, for CALVADOS-2 (C2) and Mpipi-Recharged (MR), and agreement with the measured series, given as the fraction of compacting series predicted to compact and the mean absolute error (MAE, percent per K) over 40 comparisons. BAAI rows reimplement the method of Chao et al. (2023) on our labels, ^*a*^trained on “plain” CALVADOS-2 sizes and scored on its 20 comparisons.

|  | Folds |  | Viruses |  | Measured |  |
| Model | C2 | MR | C2 | MR | Sign | MAE |
|---|---|---|---|---|---|---|
| ResponseNet | 0.89 | 0.86 | 0.85 | 0.84 | 0.97 | 0.21 |
| Boosted trees | 0.90 | 0.82 | 0.87 | 0.77 | 0.94 | 0.24 |
| IDP-ESM2-150M | 0.81 | 0.73 | 0.77 | 0.64 | – | – |
| ESM-2 650M | 0.80 | 0.73 | 0.74 | 0.68 | – | – |
| BAAI network | – | – | 0.80 | 0.74 | 0.81 | 0.39 |
| Charge and length rule | – | – | 0.36 | 0.36 | 1.00 | 0.16 |
| Constant (mean response) | – | – | – | – | 1.00 | 0.16 |
| “Calibrated” simulations | – | – | – | – | 0.97 | 0.23 |
| “Plain” simulations | – | – | – | – | 0.00 | 0.40 |
| Plain-label ResponseNet | – | – | – | – | 0.00 | 0.40 |
| BAAI with *T*<sup>*a*</sup> | – | – | – | – | 0.00 | 0.41 |

The size of the response is matched where experiment measures size directly. Against SAXS and smFRET, the “calibrated” model agrees with the measured slopes on average (mean difference +0.04% per K), whereas hydrodynamic radii from DLS, diffusion NMR and sedimentation shrink by about 0.2% per K more than predicted (Fig. 2b), a split that Histatin 5 shows within a single protein, since its *R*_*g*_ barely changes while its hydrodynamic radius shrinks (Jephthah et al., 2019). The five designed elastin-like chains, which compact in vitro (−0.28 to − 0.40% per K) although they carry almost no charge, are the clear exception, and Section 4.4 shows how the model’s own decomposition picks them out.

### 4.2 Accuracy on held-out proteins and kingdoms

We next measured accuracy against the simulated response on proteins held out of training. Across homology folds, ResponseNet predicts the CALVADOS-2 response with *R*^2^ = 0.887 ± 0.002 and the Mpipi-Recharged response with 0.862 ± 0.001 (Fig. 3b). On regions from Viruses, held out as a kingdom, it reaches 0.851 ± 0.011 and 0.838 ± 0.005, and averaging the five seeds raises the CALVADOS-2 value to 0.89 (Fig. 3a). The decomposition also holds term by term, with *R*^2^ of 0.83, 0.89 and 0.95 for the fixed-solvent, charged-group and transfer free-energy terms in CALVADOS-2 and 0.90, 0.88 and 0.94 in Mpipi-Recharged (Fig. 4), so the physical terms are predicted as accurately as their sum. A rule on charge and length alone explains about a third of the variance (*R*^2^ = 0.36), so the sequence model captures much more than the rule that charged chains compact.

**Figure 3.**
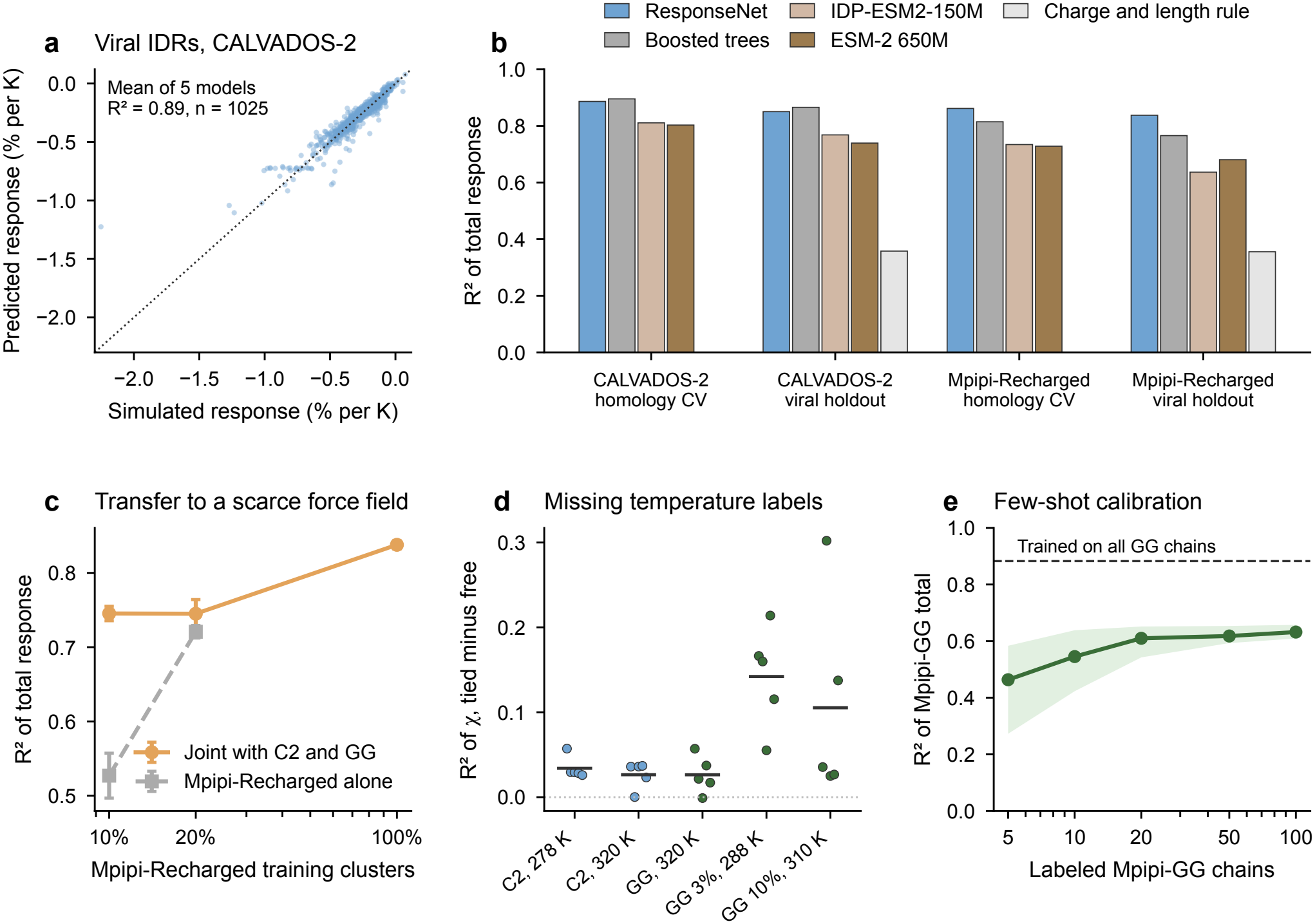
ResponseNet is accurate on held-out proteins and helps most where simulations are scarce. (a) Predicted against simulated response of the 1,025 regions from Viruses held out of training, mean of five models. (b) *R*^2^ of the total response for each model across homology folds and on regions from Viruses. (c) *R*^2^ for Mpipi-Recharged when it keeps 10, 20 or 100% of its training clusters, trained alone or with CALVADOS-2 and Mpipi-GG (mean ± standard error of five seeds). (d) Gain in *R*^2^ of *χ* from tying it to the size curve, at temperatures outside the training range and with few training chains, per seed (points) and on average (bars). (e) *R*^2^ of the Mpipi-GG response when that force field is held out and calibrated on a few labeled chains (median and interquartile range of 250 draws), against a model trained on all Mpipi-GG chains (dashed).

**Figure 4.**
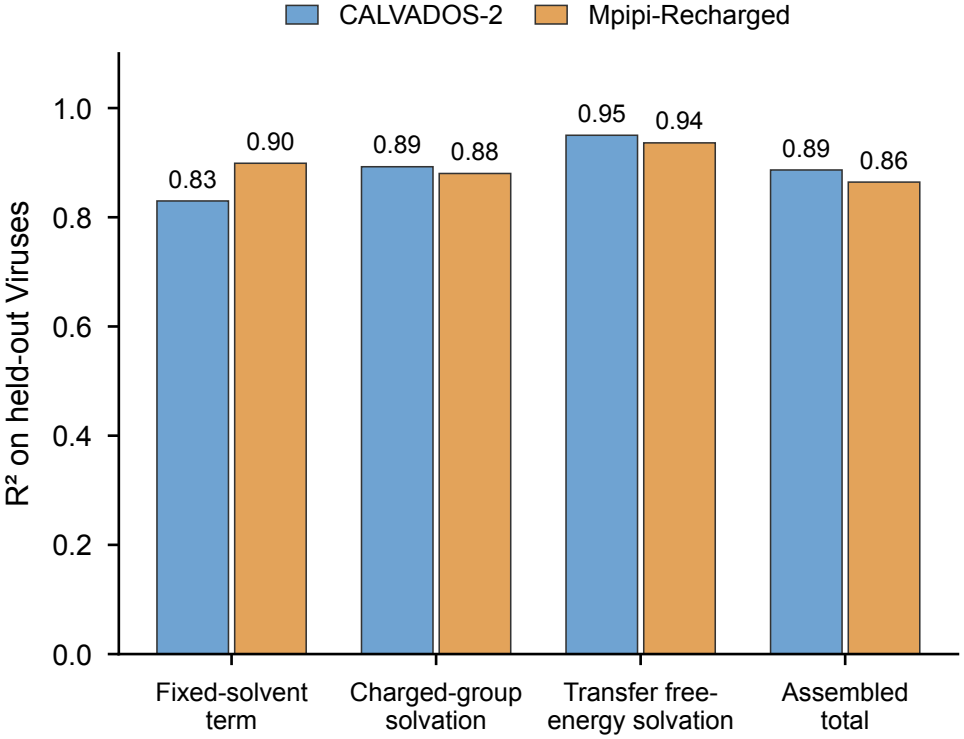
Each physical term is predicted accurately for held-out proteins. *R*^2^ of the fixed-solvent term *χ*, the charged-group solvation term *γ*_*h*_*C*_hyd_, the transfer free-energy solvation term *γ*_TEA_*C*_TEA_ and their sum for the 1,025 regions from Viruses held out of training, mean of five models. The transfer free-energy term varies little between chains, so it adds little to the total.

The network is also fast. One ResponseNet model predicts the full response of all 10,282 regions in 1.7 s on a single Mac GPU, the five-model ensemble in 5.1 s, and one model in 11.4 s on a CPU, so a whole proteome can be screened for chains that compact or expand within seconds. A proteome-scale run illustrates this, since the three-model ensemble predicted both force fields for 575,305 disordered regions from 1,448 reference proteomes of Bacteria and Archaea in 3.7 minutes on the same GPU. Speed alone does not recover the physics, however. Trained as published on “plain” CALVADOS-2 sizes, the network of Chao et al. (2023) predicts compaction for none of the 16 compacting series, with a mean error of 0.41% per K, and its *R*^2^ for the calibrated total response on regions from Viruses is −3.9, against 0.85 for ResponseNet. The direction of the response thus comes from the solvation terms and not from the size of the network or of the training set.

### 4.3. Physics and shared force fields help where simulations are scarce

With labels for every chain at every temperature, tying *χ* to the derivative of the size curve gave the same accuracy as a free *χ* output, so we asked where the tie matters (Fig. 3d). Trained at 288 to 310 K, the tied model predicted *χ* at 278 and 320 K better than a free output extrapolated from its own predictions, by 0.034 and 0.026 in *R*^2^, in all five seeds. Trained on sizes alone, with no *χ* labels at all, it still recovered *χ* with *R*^2^ = 0.70 in CALVADOS-2 and 0.60 in Mpipi-GG, which a free output cannot do. In Mpipi-GG, the smallest force field, the tie improved *χ* at hidden temperatures by 0.14 with 3% of the training chains and by about 0.1 with 10%, while interpolation between dense labels showed no benefit, since *χ* is nearly linear in temperature. As with conservative forces in machine-learned potentials (Bigi et al., 2024), the constraint therefore buys consistency and data efficiency rather than accuracy where data are plentiful.

Sharing one network across force fields behaves the same way. With every chain labeled in every force field, training Mpipi-Recharged jointly with the others gave no gain, as expected when tasks are observed on the same inputs (Bonilla et al., 2007). When Mpipi-Recharged kept only 10% of its training clusters, however, joint training raised its *R*^2^ from 0.53 to 0.75 in all five seeds (Fig. 3c), and the gain shrank to 0.02 at 20%. A force field held out entirely transfers its susceptibility but not the scale of its solvation terms (Mpipi-GG *χ* with *R*^2^ = 0.65, response *R*^2^ *<* 0), and an affine calibration of the predicted terms on a handful of its chains recovers most of the response, with *R*^2^ of 0.46 from 5 chains and 0.61 from 20 (Fig. 3e). A new force field or solution condition would therefore need tens of simulations rather than thousands.

### 4.4. Aromatic residues set the fixed-solvent term and charged residues the solvation terms

Having shown that the model predicts the response, we asked which features of a sequence set each of its terms. Gradient-times-input attributions on held-out chains give a consistent picture in both force fields (Fig. 5a). Aspartate, glutamate and arginine carry the solvation terms, which drive compaction, whereas phenylalanine, tyrosine and tryptophan carry the fixed-solvent term, which drives expansion as their sticker contacts weaken with temperature, and permutation importance on the descriptor models agrees. The same pattern appears along a single chain (Fig. 5c). Across all chains, the fixed-solvent term alone would expand 97.7% of them, yet 98.5% compact, since solvation outweighs it (Fig. 5b), and the share of the response carried by solvation rises with the fraction of charged residues (Spearman *ρ* = 0.76) and falls with stickiness (*ρ* =− 0.65). The 154 chains that expand as temperature increases are almost uncharged (fraction of charged residues 0.04 against 0.30), sticky and rich in aromatic residues, and ResponseNet reproduces both terms on held-out chains (*R*^2^ of 0.82 to 0.89). These exceptions occupy the same region of sequence space as the elastin-like chains of Section 4.1, so the decomposition identifies the chains that compact through routes beyond charged-group solvation.

**Figure 5.**
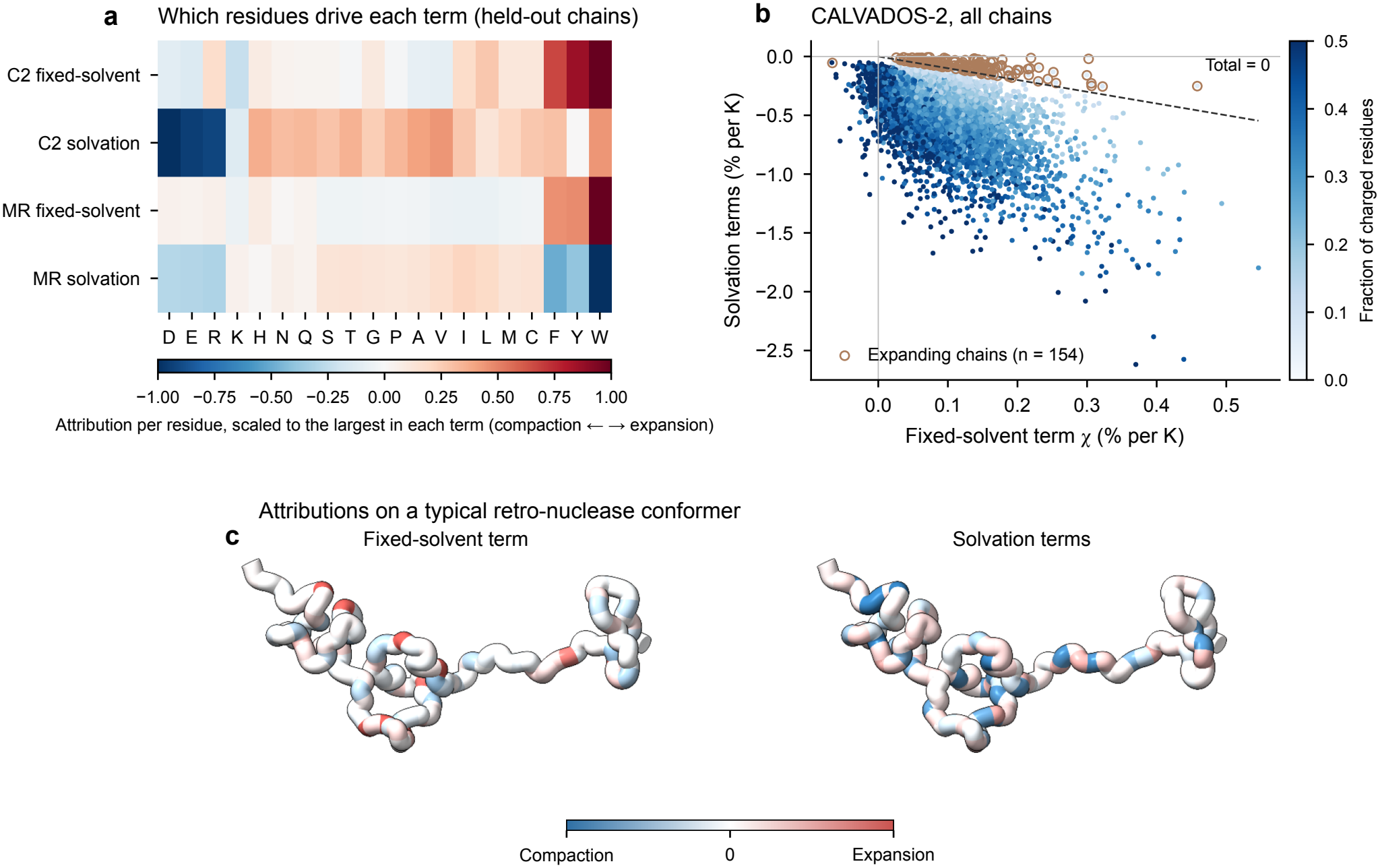
Aromatic residues set the fixed-solvent term and charged residues the solvation terms. (a) Mean gradient-times-input attribution per residue type on held-out chains, scaled to the largest value of each term, for CALVADOS-2 (C2) and Mpipi-Recharged (MR). (b) Fixed-solvent term against solvation terms for all CALVADOS-2 chains, colored by the fraction of charged residues, with the 154 chains that expand as temperature increases circled. (c) Attributions along the typical retro-nuclease conformer of Fig. 1b.

## 5. Discussion

ResponseNet predicts how disordered proteins respond to temperature from sequence alone, and it explains each prediction as a balance between a fixed-solvent term set by aromatic stickers and solvation terms set by charged residues. Three lines of evidence support it. Its solvation terms turn the predicted direction of the response from expansion to the compaction seen in experiment, across all 18 measured series, including the elastin-like chains that carry almost no charge. Its predictions also hold on proteins and on a kingdom held out of training, and its decomposition is reproduced on held-out chains. Since the response is assembled from physically defined terms with analytic strengths, the same model can be recalibrated to new force fields or solvent conditions with a few simulations, and the tie between sizes and slopes keeps its temperature curves consistent beyond the temperatures it was trained on.

These properties matter for questions that simulations alone cannot reach at scale. Nearly all disordered regions (98.5% in the “calibrated” description) compact as temperature increases, so a shift in temperature, such as during fever or heat stress, changes the dimensions of most of them at once. A fast predictor of temperature response can screen whole proteomes for disordered regions that behave as thermosensors, compare orthologues from organisms that live at different temperatures, and guide the design of thermoresponsive protein polymers, and in each case it states which residues produce the response.

Our approach has limitations, and each points to a next step. The model inherits the physics it learns, so it reproduces the direction of measured responses more closely than their size. Accuracy also falls for longer chains, and the held-out kingdom consists mostly of short proteins. In CALVADOS-2, the mean absolute error is 0.025% per K for the 825 held-out chains of up to 100 residues and 0.127% per K for the 39 chains of 200 to 400 residues, with *R*^2^ falling from 0.92 to 0.74 (0.040 and 0.101% per K in Mpipi-Recharged), and the four longer chains are too few to score.

In conclusion, defining a model’s outputs through physics gives a predictor of IDP temperature response that is accurate on held-out proteins, efficient where simulations are scarce, and able to say why each sequence responds as it does.

## Acknowledgements

Computations were performed on the GAIVI cluster of the University of South Florida.

## Funding

This work received no external funding.

## Data availability

Training labels derive from the BENDER ensembles (Velasquez and Rahman, 2026). Code, trained models, the cluster assignments and the digitized measured series are available at https://github.com/Sabian98/responsenet. Renders were made with UCSF ChimeraX (Meng et al., 2023). The labels of all 21,671 chains are also in the folder data/labels of github.com/Sabian98/conformational-susceptibility.

## Notes

### Competing Interest Statement

The authors have declared no competing interest.

### Summary of Updates

This version updates the following. First, we added a citation to Chen and Zeng, JACS Au 2026, volume 6, page 4478, for the temperature dependent hydration free energy term on which the calibrated description builds, and we now state in the Introduction and Methods how our charged group term and the saturation of both terms extend it. Second, we removed the citations of an unpublished manuscript, so the calibrated description of the temperature response, its equation and its strengths are now defined entirely within this paper. Third, the Data availability section now also points to the per chain simulation labels, which are in the data labels folder of the GitHub repository Sabian98 conformational-susceptibility. Fourth, in panel b of Figure 1 we removed a color bar labeled cold and hot that carried no data, and the caption now states that 338 K is the upper end of the measured range of retro-nuclease. Fifth, we improved the layout so that Table 1 and Figure 5 appear before the reference list and a long web address no longer runs into the margin. No results or conclusions were changed in this revision.

